# Hematopoietic stem cell derived macrophage restricted delivery platform for gliomas

**DOI:** 10.64898/2026.12.04.771282

**Authors:** Jianzhong Zhang, Edward J. Allen, Víctor A Arrieta, Ningjia Zhou, Heba Ali, Venkatanagasai Raju Alluri, Michael D McRaven, Sergio Barajas, Adam M Sonabend, Amy B Heimberger, Yan Liu, Ajit Chande, Atique U Ahmed, Pouya Jamshidi, Maciej S Lesniak, Jason M Miska, Catalina Lee-Chang, Peng Zhang, Thomas J Hope, Crismita Dmello

## Abstract

Glioblastoma (GBM) has shown limited responsiveness to current immunotherapies. Tumor-associated macrophages (TAMs) constitute up to 50% of the cellular composition with 85% of TAMs originating from infiltrating macrophages/monocytes, while the remaining 15% are brain-resident microglia. Current adoptive cell therapies have shown limited frequency, distribution, and persistence in the glioma tumor microenvironment (TME). To overcome this, we developed a macrophage-restricted gene delivery platform using lentiviral engineered hematopoietic stem cells (HSCs). To achieve lineage specificity, the human CD68 (hCD68) promoter was utilized which demonstrates strong gene expression across both human and murine macrophages. Transplantation of donor CD45.1 HSCs into lethally irradiated recipient CD45.2 mice leads to reconstitution of blood lineages that were stably maintained over a 2-month monitoring period. Intracranial implantation of murine glioma cells seven weeks post-HSC transplantation resulted in infiltration of over 90% donor-derived CD68⁺ myeloid cells into the brain TME. In a post-tumor implantation cohort, recipient mice underwent intracranial implantation of murine glioma cells followed by transplantation. Using a hCD68 promoter-driven mCherry lentivirus reporter system, mCherry expression was detected in 40.1% ± 6.3% of CD68⁺ donor-derived TAMs but was absent in donor-derived CD68⁺ lineages from the spleen, peripheral blood, and bone marrow. Collectively, these results demonstrate the potential of utilizing our macrophage-restricted, TME-induced, HSC-based gene delivery platform for a variety of payloads, alone, or in combination with existing immunotherapies, for glioma and other immunosuppressive malignancies.

## INTRODUCTION

Gliomas are a type of common primary brain tumors^1^. Glioblastoma (GBM) is the most aggressive type of gliomas with median survival of 15-18 months^2^. Currently, the standard of care for GBM consists of combination of surgery, radiation therapy, and chemotherapy; however, clinical efficacy remains unsatisfactory^3^. Immunotherapy harnesses the host immune system to target cancer^4,5^. Although these types of strategies confer a survival benefit across multiple types of malignancies, they have not shown clear benefit in GBM^6^. Tumor associated macrophages (TAMs) in gliomas are highly immunosuppressive, crosstalk with other immune cells^7^, and are the dominant immune cell population in the GBM tumor microenvironment (TME)^8^. Further confounding immunological recognition and tumor clearance of GBM is the blood-brain-barrier (BBB)^9^, a paucity of cytotoxic T cells sequestered in the bone marrow^10^, and multiple heterogenous mechanisms of immune suppression that impair the strength and durability of immune response^11^. To achieve a safe and efficient strategy for glioma immunotherapy, we developed a lentiviral-based hematopoietic stem cell (HSC) platform for macrophage-restricted expression of genes of interest (Figure 1).

**Figure 1:**
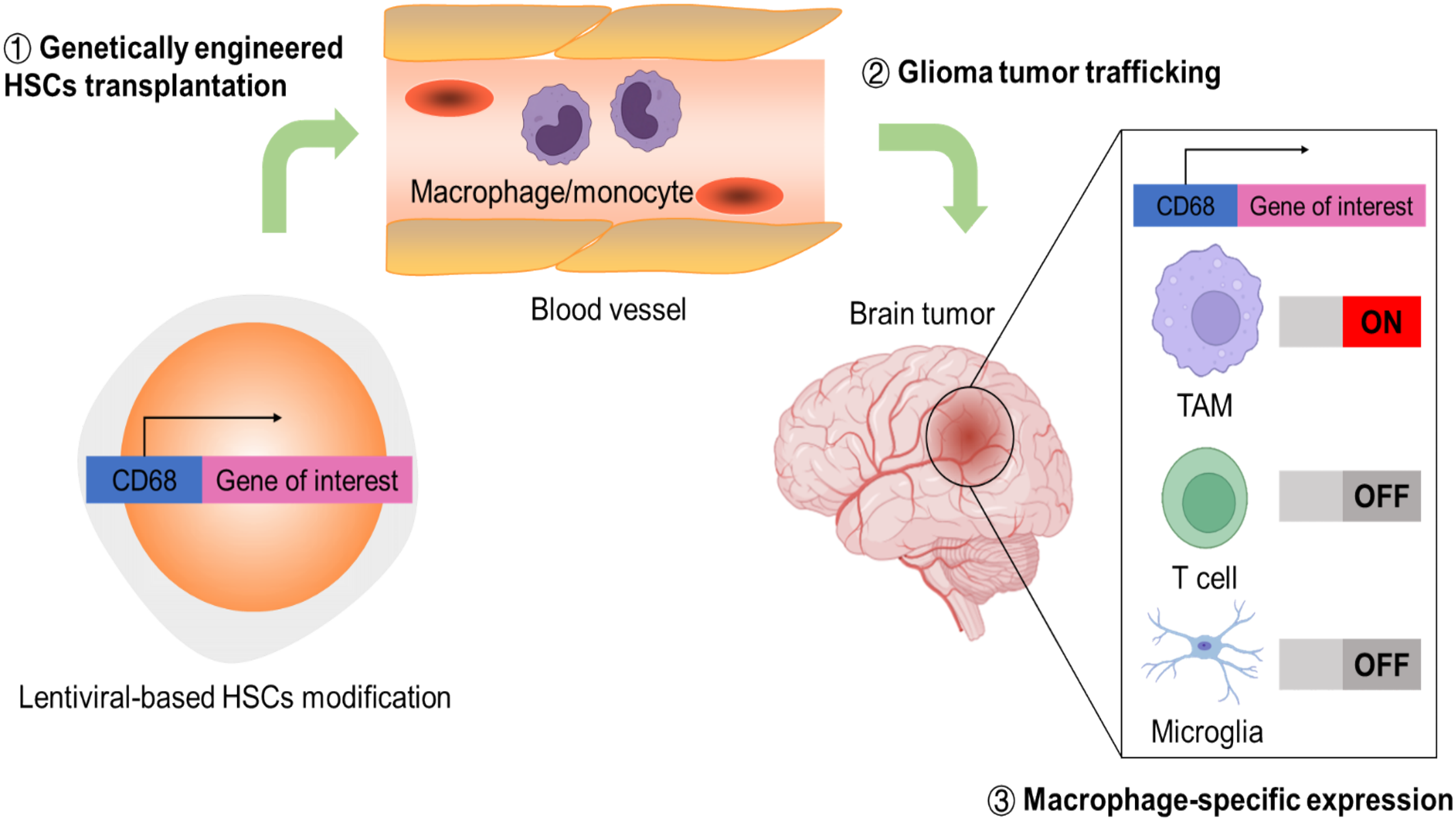
Schematic illustration of the lentiviral-based HSC platform for glioma treatment. Lentiviruses carrying a CD68 promoter-driven fluorescent marker were used to transduce bone marrow derived HSCs. Following transplantation, HSC-derived macrophage/monocyte lineages traffick to the brain glioma tumor site and differentiate into TAMs within the TME. Under control of the hCD68 promoter, transgene expression is selectively activated in donor HSC derived TAMs (“ON”) but remained inactive in T cells (“OFF”) and brain resident microglia (“OFF”). This cell therapy platform can be harnessed to deliver the payload encoding a gene of interest.

HSCs can be derived from the bone marrow, peripheral blood, or umbilical cord blood^12,13^. HSCs possess the ability to differentiate into all mature blood cell lineages including red blood cells, platelets and white blood cells. Typically, autologous HSCs are collected, genetically modified, and then used for transplantation^14^. The FDA has approved several HSCs therapies typically used for inherited monogenic diseases^15,16^ that include lentiviral (LV)-based cell therapies such as ZYNTEGLO™^17^, SKYSONA™^18^ and LYFGENIA™^19^.

Currently available immunotherapies have shown limited responses in GBM^20–22^ due to a number of limitations including low levels of cytotoxic effector T cells and an immunosuppressive TME. TAMs constitute up to 50% of the cellular composition in GBM, and ∼85% of TAMs are infiltrating macrophages/monocytes, while the remaining 15% are brain resident microglia^23^. However, existing strategies lack specificity and durability, often resulting in systemic toxicity^24,25^. The natural tumor homing characteristics of the HSC can be leveraged to express genes of interest to reprogram the TME. Long term in vivo persistence with self-renewal capabilities^26^ would provide durable designated functions in contrast to other types of cell therapies. HSC-based therapeutic approaches have emerged for treating GBM, underscoring their practical potential in this context. For example, a clinical trial has studied engineered HSCs expressing P140K MGMT in GBM patients (NCT01269424).

Safe delivery and precise modulation of the glioma TME requires specificity. As such, we leveraged the human CD68 (hCD68) promoter^27^, which is well characterized and highly used in clinical trials. The rationale for selecting human CD68 promoter (hCD68)^28^ and no other macrophage lineage promoters examples: c-fms (CSF-1R), CD11b, Scavenger Receptor-A (SR-A), the human lysozyme, CD163 to drive expression is because of its lineage specificity (expression restricted to matured macrophages)^29,30^, cross-species functionality (drives gene expression in both human and murine macrophages)^31^ and that CD68 is upregulated in TAMs^32,33^. In this study, transplantation of donor CD45.1 HSCs into lethally irradiated recipient CD45.2 mice reconstituted blood lineages in peripheral blood, bone marrow and spleen, which were stably maintained for over a 2-month monitoring period. Intracranial implantation of murine gliomas seven weeks post-HSC transplantation led to infiltration of over 90% of the donor CD68⁺ myeloid cells into the brain TME. In an established orthotopic glioma model, transplantation with donor HSCs engineered with a hCD68 promoter-driven mCherry lentivirus, 40.1% ± 6.3% of CD68⁺ donor-derived TAMs trafficked to the brain whereas no obvious mCherry signal was detected in donor-derived CD68⁺ lineages from the spleen, peripheral blood, and bone marrow. The lentiviral-based HSC platform demonstrated safety and efficient differentiation in the glioma tumor bearing model. As such, this platform represents a novel strategy for modulating the glioma TME.

## RESULTS

### CD68 is highly expressed in human GBM samples and mouse glioma models

Single-cell RNA-seq data of human GBM show that CD68 is preferentially expressed in TAMs (Fig. 2A, 2B). Quantitative analysis indicates that there is a higher CD68 expression in TAMs compared to other cell types (Fig. 2C). Multiplex tissue imaging was used to analyze the expression of CD68 in the GBM TME (Fig. 2D), which indicated the high expression of CD68 in CD163^+^ macrophages at the protein level (Fig. 2E). Moreover, the immunohistochemistry (IHC) image proved that CD68^+^ macrophages infiltrates in the intraparenchymal (Fig. 2F). Using paired PBMC and GBM tumor samples (Fig. 2G-I), CD68 expression was higher in the GBM relative to the matched PBMCs samples and preferentially expressed in the macrophage, monocytes and microglia cell lineages (Fig. 2I, 2J, 2K). In parallel, CD68 is highly expressed in macrophages in RCAS^34^ and CT-2A mouse glioma models (Fig. 2L, 2M), consistent with human data. Furthermore, our RNA-seq analysis showed that CD68 expression is enhanced in myeloid cells from brain tumors after standard radiation therapy (RT), indicating an improved infiltration of myeloid cells into brain tumors or upregulation of CD68 in myeloid cells (Fig. 2N, 2O). Collectively, these data demonstrated that CD68 is highly expressed in the myeloid cell population in human GBM samples and mouse glioma models.

**Figure 2:**
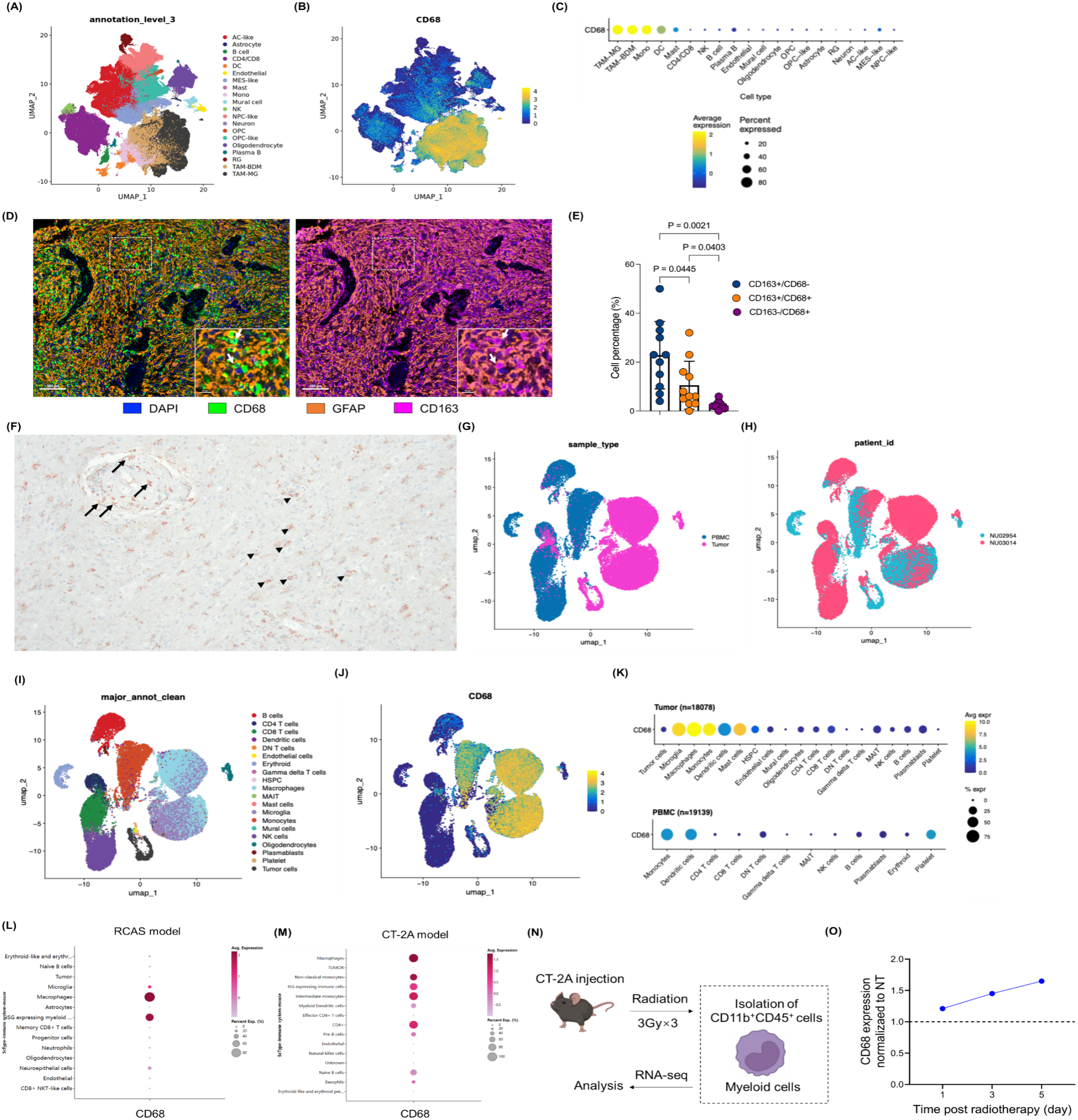
Human GBM and murine gliomas demonstrate high expression of CD68 at mRNA and protein levels. (A) Distribution of clusters in human glioblastoma. (B) Expression of CD68 in different clusters. (C) Quantitative analysis of CD68 across cell subtypes. (D) Representative examples of multiplex immunofluorescence images. Scale bar: 100 μm. (E) Analysis of cell percentage of CD163^+^/CD68^-^, CD163^+^/CD68^+^, and CD163^-^/CD68^+^ cells. (F) Representative immunohistochemistry (IHC) image of CD68 (PGM1) from GBM patients. n=5. Labeling of histocytes around the blood vessels (arrow) and intraparenchymal in recurrent glioblastoma (arrowhead). Magnification: 50X. (G) Distribution of clusters in brain tumor sample and paired PBMC. (H) Distribution of clusters in brain tumor samples from different patients. (I) Distribution of each cluster in brain tumor sample and paired PBMC. (J) Expression of CD68 in each cluster. (K) Quantitative analysis of CD68 in different cell subtypes from brain tumors and PBMC respectively. (L) CD68 expression in different cell subtypes from brain tumors in RCAS model. (M) CD68 expression in different cell subtypes from brain tumors in CT-2A model. (N) Schematic illustration of the workflow for RNA-seq analysis after RT. (O) RNA-seq analysis of CD68 expression in RT and non-treatment (NT) mice.

### CD68 promoter drives macrophage-restricted transgene expression

Given the higher propensity of CD68 expression in macrophages within the TME of both human and mouse brains, CD68 was selected to drive macrophage-restricted transgene expression. As a proof of concept, EF1α-mCherry and CD68-mCherry lentiviruses were constructed. In the CD68-high macrophage cell line RAW264.7, CD68-mCherry lentivirus transduction resulted in dose-dependent mCherry expression across different multiplicities of infection (MOIs) (Fig. 3A-C). Similarly, EF1α-mCherry lentivirus transduction of RAW264.7 cells also produced dose-dependent mCherry expression under varying MOIs (Fig. 3D-F). In contrast, in the CD68-low neural stem cell line HB1.F3.CD21, the proportion of mCherry-positive cells following CD68-mCherry lentivirus transduction was very low, even at an MOI of 50. In comparison, EF1α-mCherry lentivirus transduction showed dose dependent increase in the neural stem cells (Fig. 3G). Together, these results demonstrate that CD68 promoter drives macrophage-restricted transgene expression, as evidenced by the differential mCherry expression observed in RAW264.7 and HB1.F3.CD21 cells under CD68 versus EF1α promoters.

**Figure 3:**
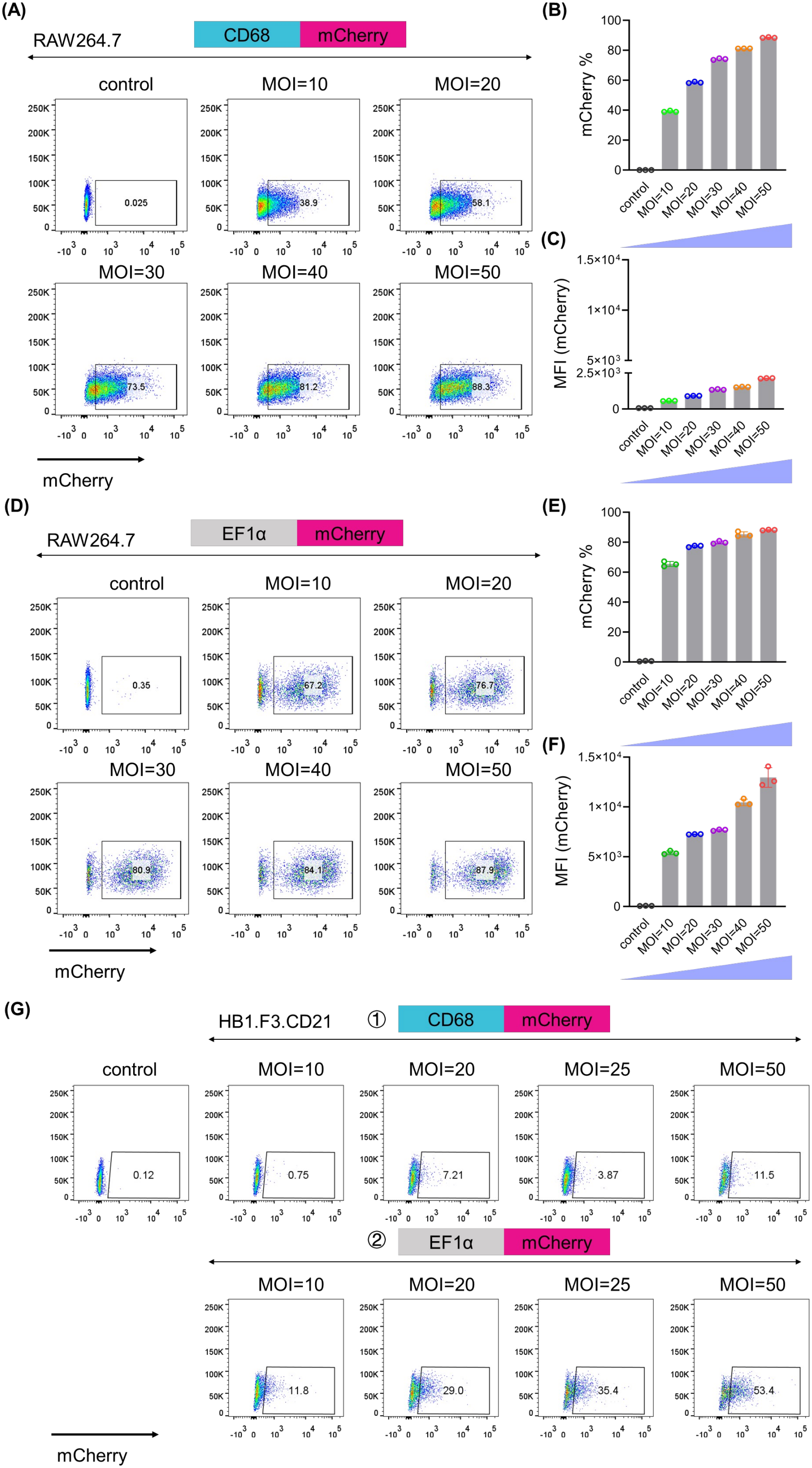
The CD68 promoter drives macrophage-restricted transgene expression. (A) Representative images of mCherry positive macrophages after CD68-mCherry virus transduction. (B) Analysis of mCherry positive macrophages after CD68-mCherry virus transduction under different MOIs (n=3). (C) Mean fluorescence intensity (MFI) of mCherry in CD68-mCherry virus transduced macrophages under different MOIs (n=3). (D) Representative images of mCherry positive macrophages after EF1α-mCherry virus transduction. (E) Analysis of mCherry positive macrophages after EF1α-mCherry virus transduction under different MOIs (n=3). (F) Mean fluorescence intensity (MFI) of mCherry in EF1α-mCherry virus transduced macrophages under different MOIs (n=3). (G) Ratio of mCherry positive HB1.F3.CD21 cells after virus transduction under different MOIs.

### In vitro differentiation of HSCs gives rise to CD68⁺ macrophages

HSCs were isolated from mouse bone marrow using a lineage depletion kit and maintained in stem cell media (Fig. 4A). HSC isolation did not affect cell viability when assessed by comparison with unfractionated bone marrow cells prior to isolation (Fig. 4B). Lineage-positive populations, including biotin⁺CD11b⁺ cells, were largely absent in the isolated HSC fraction (Fig. 4C), with significant reduction in both CD11b⁺ and biotin⁺ populations (Fig. 4D, 4E). In contrast, expression of the stemness marker CD117 was significantly enriched in the isolated HSCs (Fig. 4F). To assess differentiation potential, the isolated HSCs were cultured with M-CSF to induce BMDMs (Fig. 4G). Increased CD11b expression confirmed successful macrophage differentiation (Fig. 4H). Furthermore, RT-qPCR and flow cytometry analyses demonstrated higher CD68 expression in BMDMs compared with HSCs (Fig. 4I, 4J). Collectively, these data demonstrate that the isolated HSCs remain viable and retain the capacity to differentiate into CD68⁺ macrophages *in vitro*.

**Figure 4:**
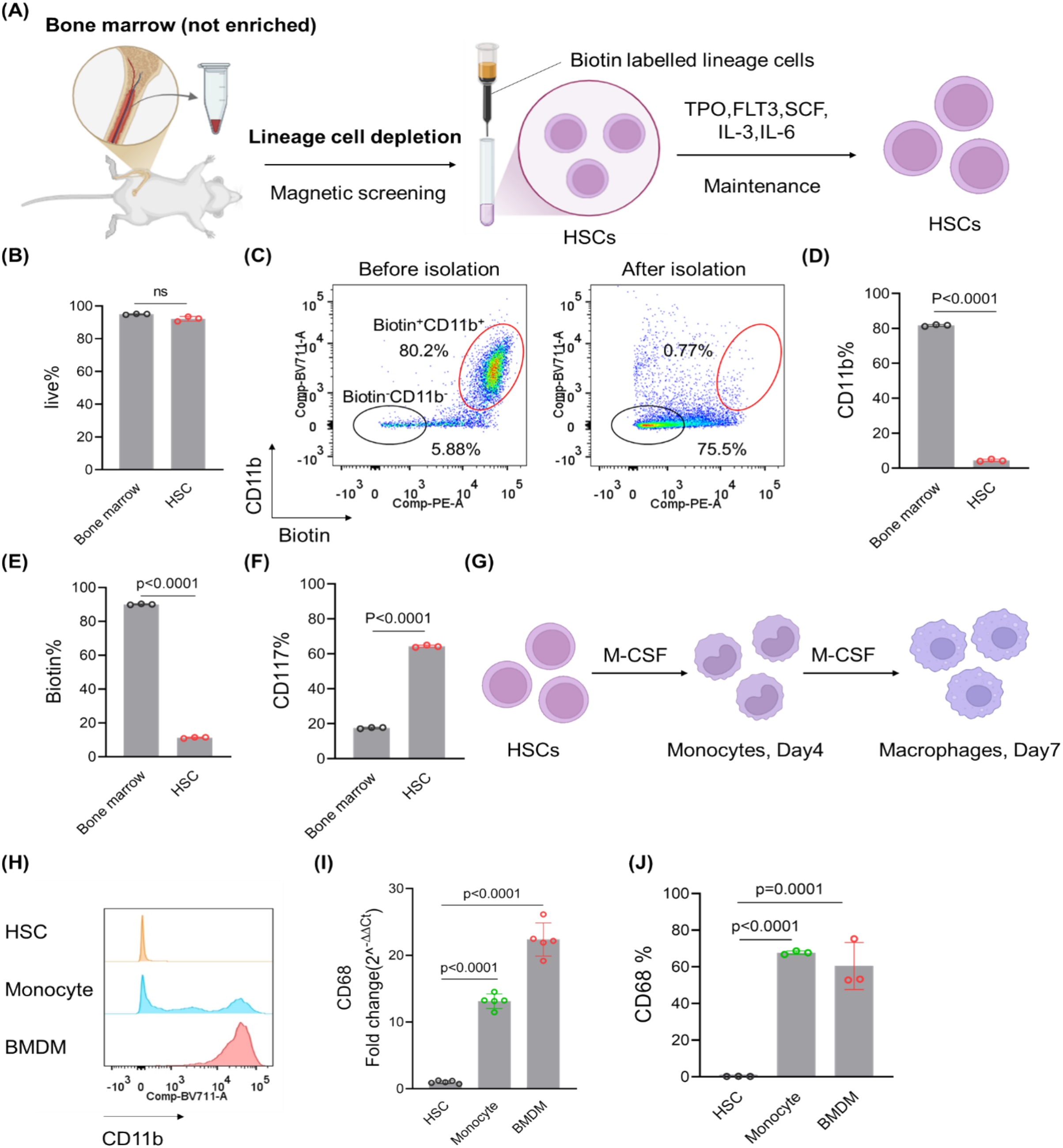
In vitro differentiation of HSCs give rise to CD68⁺ macrophages. (A) The workflow for HSCs isolation and maintenance. (B) The viability of bone marrow and HSCs (n=3). (C) Representative images of cell clusters before and after isolation (Biotin^+^CD11b^+^ and Biotin^-^CD11b^-^). (D) The ratio of CD11b^+^ cells (n=3). (E) The ratio of biotin^+^ cells (n=3). (F) The ratio of CD117^+^ cells (n=3). (G) The workflow for macrophages inducing from HSCs. (H) Representative image of flow cytometry analysis for CD11b. (I) CD68 gene expression analysis in HSCs, monocyte, and BMDM by RT-qPCR (n=5). (J) The ratio of CD68^+^ cells in HSCs, monocyte, and BMDM (n=3).

### High vector copy number (VCN) is attained in HSC following lentiviral-mediated transduction

To evaluate the efficiency of lentiviral transduction in HSCs, the EF1α-mCherry lentivirus was used as a reporter (Fig. 5A). With the use of RetroNectin and LentiBoost, mCherry-positive HSCs reached approximately 27.5% following EF1α-mCherry lentiviral transduction (MOI=100) (Fig. 5B), demonstrating the feasibility of lentiviral-based gene delivery in HSCs. Transduced HSCs were subsequently differentiated into BMDMs or TAMs using M-CSF or tumor-conditioned media following CD68-mCherry-WPRE lentiviral transduction (MOI=100) (Fig. 5C). Enhanced expression of macrophage markers CD11b, CD68, CD206, and F4/80 confirmed successful differentiation into BMDMs and TAMs (Fig. 5D-G). To quantify the vector copy number (VCN) following transduction, quantitative PCR was performed to measure expression of the woodchuck hepatitis virus post-transcriptional regulatory element (WPRE)^35^ normalized to the single-copy endogenous reference gene ribonuclease P protein subunit p30 (RPP30)^36^ (Fig. 5H). High VCNs were detected in the transduced HSCs, with a reduction upon differentiation into BMDMs and TAMs. Importantly, transduction did not impair differentiation capacity (Fig. 5I). Collectively, these data demonstrate that lentiviral-based transduction attains high vector copy numbers in HSCs while preserving their ability to differentiate into macrophage lineages.

**Figure 5:**
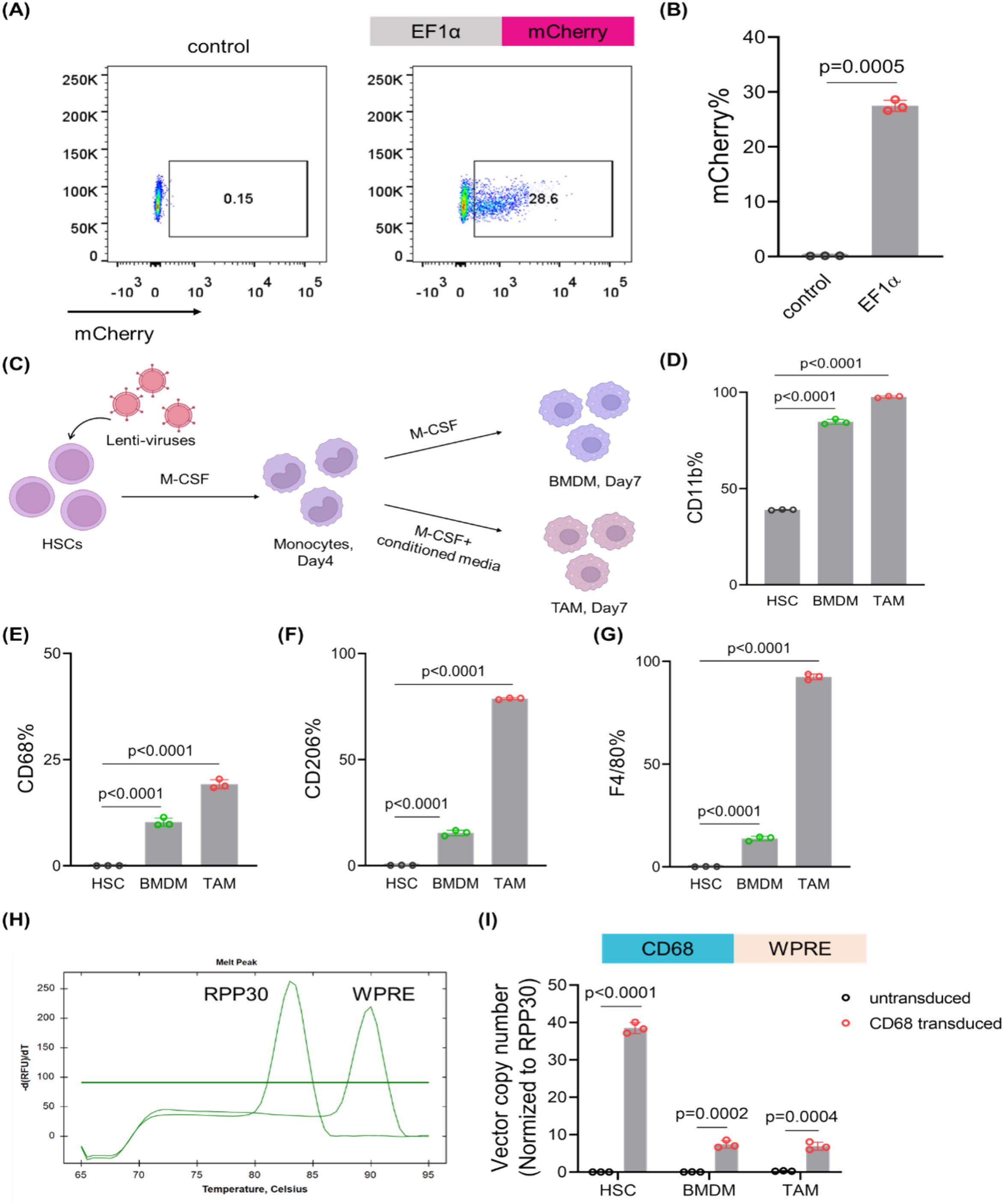
Transduced HSCs retain differentiation potential and achieve high vector copy number (VCN). (A) Representative images of EF1α-mCherry virus transduced HSCs by flow cytometry. (B) The ratio of mCherry positive HSCs after EF1α-mCherry virus transduction (n=3). (C) The workflow for BMDM and TAMs induced from HSCs. (D) The ratio of CD11b^+^ cells in HSC, BMDM and TAM (n=3). (E) The ratio of CD68^+^ cells in HSC, BMDM and TAM (n=3). (F) The ratio of CD206^+^ cells in HSC, BMDM and TAM (n=3). (G) The ratio of F4/80^+^ cells in HSC, BMDM and TAM (n=3). (H) Representative image of melting curve for WPRE and RPP30. (I) Vector copy number (VCN) determination of WPRE in HSC, BMDM, and TAM after CD68 virus transduction in HSC (n=3).

### Recruitment of HSC-derived CD68⁺ macrophages into the brain glioma microenvironment

To track the hematopoietic lineage reconstitution and glioma tumor infiltration, CD45.1/CD45.2 congenic strains were used. After myeloid cells ablation of CD45.2 mice by lethal irradiation, CD45.1 mouse derived HSCs were transplanted into the irradiated CD45.2 mice by intravenous injection (Fig. 6A). The irradiated mice experienced a slight weight loss but started to recover around day 4 post HSC transplantation (Fig. 6B). Peripheral blood was collected from wild type (WT, CD45.2 healthy control) and chimeric mice at weeks 4 and 6 post transplantation. At week 4 and 6 post-transplant, there was a high degree of engraftment with 85.2 % and 83.5% CD45.1^+^ cells, respectively (Fig. 6C). Furthermore, the distribution of subpopulations in PBMC was tested (Fig. 6D). The various blood cell lineages are reconstituted in irradiated recipient CD45.2 mice at week 4 and 6 post transplantation although there are some modest differences in the frequency of B cell and T cell compared with WT mice (Fig. 6E). Overall, these data demonstrate successful HSCs transplantation and blood lineages reconstitution.

**Figure 6:**
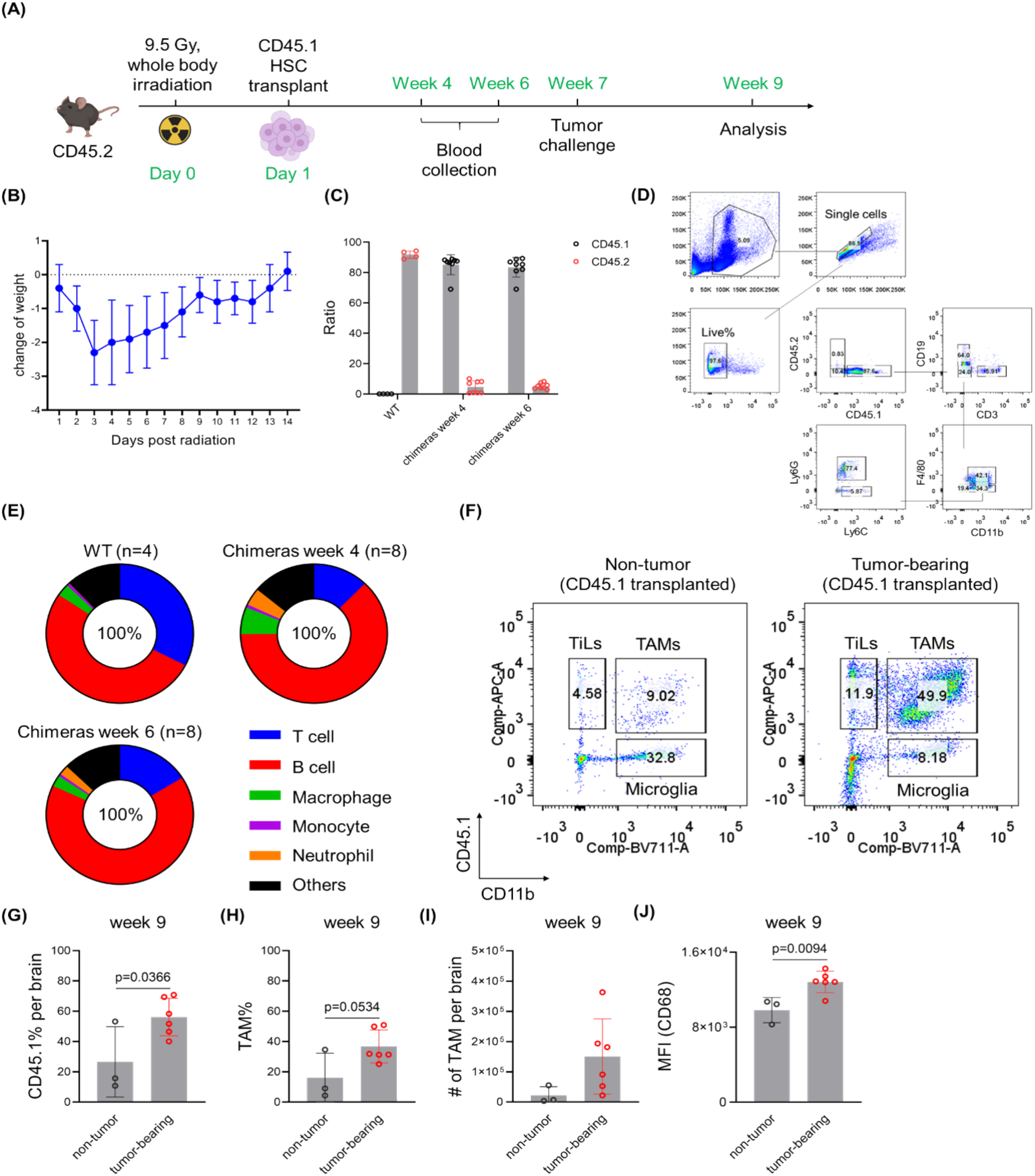
Peripheral HSC-derived CD68⁺ immune cells are efficiently recruited into the brain glioma microenvironment. (A) Experimental design for HSCs transplantation and tumor implantation. (B) The monitoring of mouse weight. (C) The ratio of CD45.1^+^ cells in PBMC from WT group (n=4) and chimera group (n=8) at week 4 and week 6 post HSCs transplantation. (D) Gating strategy for subpopulations in PBMC. (E) The distribution of PBMC subpopulations. (F) Gating strategy for brain tumor leukocytes. (G) The ratio of CD45.1^+^ cells per brain from non-tumor (n=3) and tumor-bearing mice (n=6). (H) The ratio of CD45.1^+^ TAMs per brain from non-tumor (n=3) and tumor-bearing mice (n=6). (I) The number of TAMs per brain from non-tumor (n=3) and tumor-bearing mice (n=6). (J) MFI of CD68 of TAMs from non-tumor (n=3) and tumor-bearing mice (n=6).

To quantify the trafficking of the CD45.1 transplanted HSC to brain tumors, GL261 glioma cells were intracranially implanted into the chimeric mice at week 7 post transplantation (Fig. 6A). The leukocytes from brain tumors were analyzed by flow cytometry two weeks later (Fig. 6F). CD45.1⁺ cells constituted up to 56.1% of the total leukocytes in tumor-bearing mice compared with 26.6% in non-tumor bearing mice (Fig. 6G). Within the leukocytes in the brain, CD45.1⁺ TAMs accounted for 36.8% in tumor-bearing mice and 16.0% in non-tumor mice (Fig. 6H). Absolute quantification of CD45.1⁺ TAMs with flow cytometry further confirmed increased infiltration of donor-derived macrophages following tumor implantation (Fig. 6I). Furthermore, the mean fluorescence intensity (MFI) of CD68 in TAMs was significantly higher in tumor-bearing mice relative to non-tumor mice (Fig. 6J). At the study endpoint, CD45.1⁺ cells comprised 84.1% of PBMCs in non-tumor bearing mice and 84.0% in tumor-bearing mice at week 9, indicating long-term maintenance of hematopoietic chimerism (Fig. S1A, S1B). In the bone marrow, CD45.1⁺ cells accounted for 89.8% in non-tumor mice and 88.8% in tumor-bearing mice at week 9 (Fig. S1C, S1D). Similarly, CD45.1⁺ cells constitute 79.1% of splenocytes in non-tumor mice and 79.6% in tumor-bearing mice at week 9 (Fig. S1E, S1F). Collectively, these data demonstrated efficient hematopoietic lineage reconstitution and robust infiltration of donor-derived macrophages at the brain tumor site.

### Lentiviral-based HSC platform enables efficient homing and macrophage-restricted expression in the glioma microenvironment

Having demonstrated recruitment of donor-derived macrophages to the brain tumor, we next evaluated whether macrophage-restricted transgene expression could be achieved in vivo. Following intracranial implantation of GL261 glioma cells, CD68-mCherry–transduced CD45.1 HSCs were transplanted into lethally irradiated CD45.2 recipient mice (Fig. 7A). Mice in the radiation-only (RT) group exhibited marked weight loss and were euthanized when weight loss exceeded 20%. In contrast, mice receiving RT followed by HSC transplantation experienced only transient weight loss and recovered by approximately day 5 post-transplantation (Fig. 7B). Two weeks after transplantation, an average of 91.6% of peripheral blood mononuclear cells (PBMCs) were CD45.1⁺, indicating rapid and efficient hematopoietic reconstitution (Fig. 7C; Fig. S2A). At the study endpoint, analysis of bone marrow and spleen revealed that CD45.1⁺ cells comprised 88.9% of bone marrow cells and 75.8% of splenocytes in transplanted tumor-bearing mice at week 3 (Fig. S2B-E). In the brain, 22.1% of cells were CD45.1⁺ (Fig. 7D). Flow cytometric analysis of brain immune subsets showed that CD45.1⁺ TAMs accounted for an average of 17.8% per brain, and the absolute number of donor-derived TAMs was quantified (Fig. 7E–G). Consistent with our previous observations, CD68 expression was higher in tumor-bearing mice compared with healthy controls (Fig. 7H). Transgene expression analysis revealed that while CD68 expression was higher in TAMs and microglia than in tumor-infiltrating lymphocytes (TILs) (Fig. 7I), mCherry expression was selectively detected in CD68⁺ TAMs (Fig. 7J), indicating macrophage-restricted transgene expression within the glioma TME. The VCN of WPRE in the bone marrow from transplanted tumor-bearing mice was 0.90 ± 0.16 (Fig. 7K), which is in the clinical scope as reported^14^. Collectively, these data demonstrated that the lentiviral-based HSC platform enabled macrophage-restricted transgene delivery and expression within the glioma tumor microenvironment.

**Figure 7:**
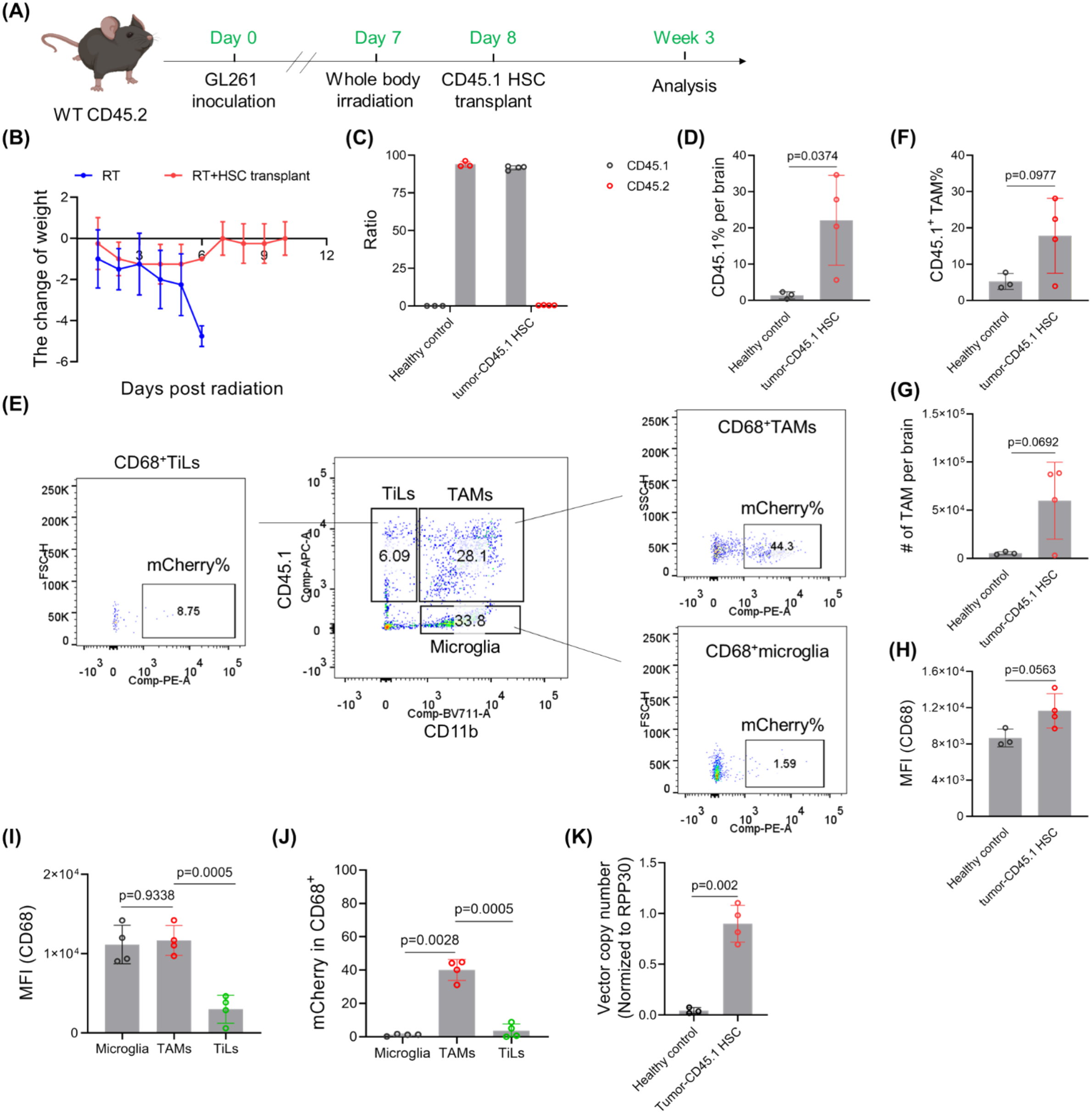
Lentiviral-based HSC platform enables macrophage-specific expression in the glioma microenvironment. (A) Experimental design for tumor implantation and HSCs transplantation. (B) The monitoring of mouse weight. (C) The ratio of CD45.1^+^ cells in PBMC from healthy control (n=3) and CD45.1 HSCs transplanted tumor-bearing mice (n=4) after two weeks post HSCs transplantation. (D) The ratio of CD45.1^+^ cells per brain from healthy control (n=3) and CD45.1 HSCs transplanted tumor-bearing mice (n=4). (E) Gating strategy for mCherry^+^ cells in CD68^+^ TAMs from the brain. (F) The ratio of CD45.1^+^ TAMs per brain from healthy control (n=3) and CD45.1 HSCs transplanted tumor-bearing mice (n=4). (G) The number of TAMs per brain from healthy control (n=3) and CD45.1 HSCs transplanted tumor-bearing mice (n=4). (H) MFI of CD68 of TAMs from healthy control (n=3) and CD45.1 HSCs transplanted tumor-bearing mice (n=4). (I) MFI of CD68 of microglia, TAMs and TiLs from CD45.1 HSCs transplanted tumor-bearing mice (n=4). (J) mCherry expression in microglia, TAMs and TiLs from CD45.1 HSCs transplanted tumor-bearing mice (n=4). (K) VCN determination of WPRE from bone marrows in healthy control (n=3) and CD45.1 HSCs transplanted tumor-bearing mice (n=4).

## DISCUSSION

Cell based immunotherapies have revolutionized tumor treatment over the last decade^37,38^. Inspiringly, chimeric antigen receptor T-cell (CAR-T) based therapies are approved by FDA for hematologic malignancies treatment^39^ and the first tumor-infiltrating lymphocyte (TIL) based cell therapeutic has been approved for melanoma treatment^40^. Although these T cell-based therapies are representative of tremendous progress, further investigation is warranted to overcome the immunosuppressive tumor microenvironment and limited T cell infiltration in solid tumors, especially gliomas^41,42^. Herein, we present HSCs based cell therapy as a platform that is efficiently recruited to the glioma tumor site and is available to deliver an immune modulatory agent. In this study, the hCD68 promoter is utilized to drive lineage-specific expression of gene of interest. Both in vitro and in vivo data show that the hCD68 promoter drives macrophage-specific transgene expression in a lentiviral-based system. By employing CD45.1/CD45.2 tracking system, we show that HSCs can achieve rapid and durable lineage reconstitution in the blood, bone marrow and spleen. Moreover, donor-derived TAMs are efficiently recruited to the brain tumor site, and the transgene is specifically expressed in TAMs.

Despite this potential, there are a number of challenges that will still need to be overcome. Lentiviral mediated engineering of autologous HSC can be technically challenging, requiring high-titers viruses. Currently, the efficient transduction for primary cells such as HSCs remains a challenge^43^ although optimized procedures and next-generation vector systems may address the problem^44,45^. Although the CD68 promoter is a moderate strength promoter, CD68 is nonetheless expressed by macrophages resident to different organs. As such off-target toxicity is possible depending on the nature of the payload and may be a safety concern^46^. TME-responsive payload release is an alternative option for future development. Alternatively, safety could be further enhanced by the incorporation of suicide gene such as the Ganciclovir (GCV)/Herpes Simplex Virus Thymidine Kinase (HSV-tk) system^47^ to terminate the engineered cells if adverse effects are noted. To evaluate the therapeutic efficacy of the genetically modified HSCs for glioma immunotherapy, various glioma and humanized mouse models will be required to establish if the signals of response are sufficiently meritorious to justify clinical translation. Finally, identify a payload that will reverse multimodal immune mediated immune suppression remains a key challenge for treatment of GBM.

In summary, we have developed a lentiviral-based HSCs platform that can be exploited to deliver a payload for modulating the GBM TME and validated the feasibility of hCD68 promoter enabled macrophage-specific expression in vitro and in vivo. This unique cell therapy platform offers a novel approach to glioma treatment by enhancing persistence, tumor tropism, and lineage-specific expression. This platform has a potential for deeper investigations about macrophage plasticity, immune circuit rewiring, tumor-immune interactions, macrophage-derived cancer vaccine, or delivery vehicles for therapeutic, cytotoxic, or metabolic agents. This platform is designed to move the field beyond short-term immune activation toward long-term, lineage-encoded immunomodulation, which is amenable to working in combination with T cell therapies, immune checkpoint inhibitors, or precision targeting of cargo to the TME.

## CONCLUDING REMARKS

Adoptive cell therapies are emerging therapeutic modality for tumor treatment. Inspired by the success of CAR-T cells in hematological oncology and to develop a feasible cell therapeutics for gliomas, we leveraged genetically engineered HSCs for lineage-specific transgene delivery in brain tumors. The self-renewal capacity of HSCs as a continuous cellular source, the intrinsic tumor tropism of macrophages, the human and mouse permissive activity of the CD68 promoter, and the inducible expression within the tumor TME confer this platform broad translational relevance for central nervous system malignancies that could be used in synergy with other immunotherapies. We demonstrate that transplanted HSCs achieve rapid and robust reconstitution of blood lineages in recipients, including peripheral blood, spleen and bone marrow. Besides, transplanted HSCs-derived TAMs efficiently infiltrate in brain tumors and the transgene is specifically expressed in TAMs. Hence, payloads such as pro-inflammatory cytokines hold the potential to be specifically delivered to brain tumors and modulate immunosuppressive TME. In this regard, this lentiviruses-based HSCs platform represents a transformative cell therapeutics for gliomas immunotherapy. Challenges include efficient ex vivo human HSCs engineering, safety concern in recipients, and the extent of therapeutic benefits for gliomas patients.

## MATERIALS AND METHODS

### HSCs isolation and maintenance

4-6 weeks old CD45.1 or CD45.2 mice (male or female) were euthanized by CO_2_ and cervical disassociation. Femurs and tibias were harvested and the bone marrow cells were collected by flushing, centrifugation, and red blood cells lysis. After cell counting, a lineage depletion kit was used (130-090-858, Miltenyi biotech). In brief, a biotin conjugated antibody cocktail against CD5, CD45R (B220), CD11b, and Ly-6G/C was used for cell binding, followed by magnetic separation with microbeads conjugated to a monoclonal anti-biotin antibody. The flow-through non-binding cells were the HSCs that were maintained in Iscove’s Modified Dulbecco’s Medium (IMDM, 12440053, Thermo Fisher Scientific) supplemented with 10% FBS and 1% penicillin/streptomycin, 100 ng/mL human TPO (300-18, PeproTech), 100 ng/mL human FLT3 (300-19, PeproTech), 100 ng/mL mouse SCF (250-03, PeproTech), 10 ng/mL mouse IL-3 (213-13, PeproTech), and 10 ng/mL human IL-6 (216-16, PeproTech).

### Lentiviral transduction

The hCD68 promoter sequence was adopted from pcDNA3-CD68 promoter/enhancer (Plasmid #34837, Addgene). The hCD68 promoter and transgene were cloned to a third-generation lentiviral backbone with a self-inactivating, replication-incompetent system, modeled after clinical-grade lentiviral design. The control EF1α virus was purchased from VectorBuilder (VB010000-9492agg). Macrophages (RAW264.7) were transduced when cell confluency reached 70%-80%. Different titers of viruses designated with 5 μg/mL polybrene were added to the cell culture media (DMEM, 10-017-CV, Corning). Then the cells were transduced by spinoculation at 1000 g for 1 h 30 minutes at 32°C. The cells were then cultured with fresh media in the cell incubator at 37°C for 48-72 h.

For HSCs transduction, cell culture plates were pre-coated with 20 μg/mL RetroNectin (T100A, Takara bio) at 4 °C for overnight. Then the lentiviruses were co-incubated in the plate at 4°C for 4 h. Afterwards, the HSCs were added to the plate with 500 μg/mL LentiBOOST (Sirion Biotech) for transduction at 1000 g for 1 h 30 minutes at 32°C. Finally, transduced HSCs were washed by PBS prior to use.

### HSCs differentiation to simulate bone marrow derived macrophages (BMDM) and tumor associated macrophages (TAM)

For BMDM differentiation, the HSCs were cultured with complete Roswell Park Memorial Institute (RPMI) 1640 media (10% FBS, 1% penicillin/streptomycin, 1×MEM Non-Essential Amino Acids, 1 mM sodium pyruvate, 10 mM HEPES, 55 μM beta-mercaptoethanol) supplemented with 40 ng/mL M-CSF (315-02, PeproTech). At day 3, the media was refreshed with 40 ng/mL M-CSF. On day 7, the BMDMs were used for experiments. For TAMs differentiation, the HSCs were cultured with complete RPMI 1640 media supplemented with 40 ng/mL M-CSF. On day 3, half fresh media and half conditioned media obtained from the supernatant of cultured GL261 glioma cells were added alongside 40 ng/mL M-CSF. On day 7, the TAMs were used for experiments.

### RT-qPCR and qPCR

For reverse transcription quantitative polymerase chain reaction (RT-qPCR), cell samples were collected and washed with cold PBS in DNase/RNase-free tubes. A total RNA extraction kit was used (74104, QIAGEN) and the concentration of total RNA was determined. cDNA was obtained using iScript cDNA synthesis kits (1725037, BIO-RAD) and amplified in cycles (1725271, BIO-RAD). For qPCR, cell samples were collected and washed with cold PBS in DNase/RNase-free tubes. A DNA extraction kit was used (D4068, ZYMO RESEARCH) and the concentration of total DNA was determined. DNA amplification was carried out (1725271, BIO-RAD) with primers generated at Integrated DNA Technologies (IDT) as summarized in Table S1.

### Flow cytometry analysis

For in vitro studies, cells were collected and washed with cold PBS. The cells were stained with live/dead staining buffer for 20 mins on ice, followed by washing with cold PBS and FACs buffer (PBS with 2% FBS) in sequence. Subsequently, non-specific binding to Fc receptors was blocked with an anti-CD16/CD32 antibody (101301, BioLegend) for 5 mins on ice and cocktail antibodies were added for biomarker staining on ice for another 30 mins. Finally, cells were washed with cold PBS and placed into FACs buffer for analysis. The antibodies used for characterization are listed in Table S2. The same methodology and antibodies were used for all subsequent analysis.

For peripheral blood mononuclear cells (PBMC) analysis, approximately 200 μL of peripheral blood was collected in blood collection tubes containing K2 EDTA (NC0879116, Fisher Scientific). Blood was transferred to 15 mL centrifuge tube and 2 mL of ACK lysis buffer (A1049201, Fisher Scientific) was added to lysis red blood cells on ice for 10 mins. Then 3 mL cold PBS were added to the above tube which was centrifuged at 300 g for 10 mins at 4°C. The supernatant was aspirated and 2 mL of ACK lysis buffer was used for further lysis at room temperature. After 2 mins, 3 mL of cold PBS was added and centrifuged at 1500 rpm for 5 mins at 4°C. Finally, the supernatant was aspirated and the remaining pellet was prepared for flow cytometry analysis.

For bone marrow cells analysis, the bone marrow was harvested from the femurs and tibias of mice. Then 2 mL of ACK lysis buffer was added to lysis red blood cells in 50 mL centrifuge tube at room temperature for 3 mins and 13 mL of complete RPMI 1640 was added for neutralization. After 1500 rpm centrifugation at 4°C for 10 mins, pellets were resuspended and filtered using a 70 μm strainer (CLS352350, Corning). Finally, cells are centrifuged at 1500 rpm for 5 mins at 4°C and the pellets were used for flow cytometry analysis.

To obtain the cells from the spleen, the spleen was collected and the tissue was disassociated with a syringe plunger (309657, BD) followed by filtered with a 70 μm strainer. After 1500 rpm centrifugation at 4°C for 10 mins, 2 mL ACK lysis buffer was used for red blood cells lysis at room temperature for 2 mins in a 50 mL centrifuge tube. Then 13 mL of complete RPMI 1640 was added for neutralization and the centrifuged pellets were filtered again after resuspension with complete RPMI 1640. Finally, the filtered single cell suspensions were centrifuged at 1500 rpm for 5 mins at 4°C and analyzed as described above.

For brain leukocytes analysis, the brain was collected after whole body perfusion with PBS through the left ventricle. Then the brain was disassociated with a homogenizer in cold Hank’s Balanced Salt Solution (HBSS, 14175095, Thermo Fisher Scientific) and filtered with a 70 μm strainer. The leukocytes were isolated with a Percoll-based density gradient centrifugation and then washed with cold PBS. Finally, the leukocytes were stained with the protocol mentioned above.

### Study approval and cohort collection

Collection and analysis of samples for this study was approved by the Northwestern University Institutional Review Board (IRB). Fresh glioblastoma tissue and matched peripheral blood were obtained from the two IDH wild-type GBM patients (NU02954 and NU03014).

### Sample collection and scRNA-seq library preparation

PBMCs were isolated from whole blood using standard density-gradient separation, and tumor specimens were processed into single-cell suspensions using enzymatic and mechanical dissociation, followed by removal of debris and filtration. Single-cell gene expression libraries were generated using the 10x Genomics Chromium platform following the manufacturer’s protocols and sequenced on an Illumina instrument. Base calling, alignment, and gene-count matrix generation were performed using the 10x Genomics Cell Ranger pipeline against a human reference genome, and filtered feature-barcode matrices were used as input for downstream analyses.

### Computational processing, QC, doublet removal, and annotation

Filtered 10x matrices from four samples (NU02954_PBMC, NU02954_Tumor, NU03014_PBMC, NU03014_Tumor) were analyzed in R using Seurat. Seurat objects were created (minimum 200 genes per cell; genes detected in ≥3 cells) and QC metrics (mitochondrial, ribosomal, and hemoglobin fractions) were calculated. Cells were filtered using sample-type–specific thresholds: PBMCs (200-4,500 genes; >500 UMIs; <15% mitochondrial) and tumor (200-7,500 genes; >500 UMIs; <20% mitochondrial).

Each sample was normalized with SCTransform (regressing mitochondrial and ribosomal percentages) followed by PCA/UMAP and clustering. Doublets were identified per sample using DoubletFinder and removed before downstream analyses. Singlets were merged for visualization and labeled by Azimuth reference mapping using the GBMap reference (annotation levels 2-4), with additional support from SingleR (Human Primary Cell Atlas) and Azimuth PBMC/cortex references. Major cell classes were derived from these predictions, and a CD68-based refinement step, and UMAP and marker-based DotPlots summarized results.

### scRNA-seq reference analysis using GBmap

The integrated GBmap glioblastoma scRNA-seq reference dataset^48^ was loaded as a Seurat object in R. Data were log-normalized, variable genes were identified (2,000; vst), scaled, and reduced by PCA (30 PCs). The reference UMAP embedding was used for visualization. Cell identities were defined using the provided annotation_level_3 labels, Ensembl IDs were mapped to gene symbols (org.Hs.eg.db), and marker expression (e.g., CD68) was visualized using FeaturePlot and DotPlot.

### Multiplex immunofluorescence imaging, phenotyping, and quantification

Human GBM slides after staining were scanned using the Vectra Polaris imaging system (Akoya Biosciences). Images were reviewed in Phenochart (v1.0.12) to select multiple regions of interest (ROIs) encompassing tumoral areas delineated by a neuropathologist to maintain consistency with immunohistochemistry (IHC) quantification. Selected ROIs were imported into inForm (v2.6.0; Akoya Biosciences) for spectral unmixing. Following unmixing, nuclear detection parameters were optimized, and cell segmentation was performed to define nuclear and cytoplasmic compartments for each cell. For each antibody panel, cell phenotyping was performed using the inForm machine-learning classifier to automatically assign cells to predefined phenotypes based on marker expression. Outputs from all tumor samples were exported as cell segmentation tables and processed in R using the Phenoptr and PhenoptrReports packages to merge files and generate consolidated outputs for each tumor sample. Consolidated files were used for downstream quantification using the Phenoptr R add-in. Final outputs were used to quantify cell densities of CD3^+^, CD68^+^, GFAP^+^, CD163^+^, CD11c^+^, and marker-negative cells (CD3^−^/CD68^−^/GFAP^−^/CD163^−^/CD11c^−^). Primary antibodies used for multiplex staining were CD3 (Dako; clone F7.2.38; M7254; channel 480; dilution 1:50; antigen retrieval pH 6), CD68 (Dako; clone PG-M1; channel 570; dilution 1:50; pH 9), GFAP (Abcam; clone EPR1034Y; channel 620; dilution 1:250; pH 6), CD163 (Abcam; clone EPR19518; channel 690; dilution 1:600; pH 9), and CD11c (Abcam; clone EP1347Y; channel 780; dilution 1:300; pH 9).

### Immunohistochemistry (IHC)

Human tumor slides from recurrent GBM patients (n=5) were stained with CD68 monoclonal antibody (PG-M1). CD68 in histocytes around the blood vessels and intraparenchymal were analyzed by neuropathologist.

### Animal experiments

All procedures were conducted in compliance with protocols approved by the Institutional Animal Care and Use Committee (IACUC) of Northwestern University. Mice were maintained in a pathogen-free environment with enough food and water. Both male and female mice were used and in vivo animal experiments were age and sex matched. For whole body irradiation, the mice were restrained with pie cage (Braintree Scientific) and 9.5 Gy was used by Gammacell 40 Exactor (Best Theratronics). After irradiation, the health status of the mice was monitored daily until the endpoint. For HSCs transplantation, mice were anaesthetized using isoflurane (Covetrus). HSCs in 100 μL PBS were transplanted with 27G insulin syringe by retro-orbital injection after topical anesthetic with 0.5% Proparacaine Hydrochloride Ophthalmic Solution. Post procedure, mice were delivered to the recover cage and sulfamethoxazole and trimethoprim containing oral suspension (Novitium pharma) was provided in the drinking water for 2 weeks. Before glioma orthotopic implantation, ketamine at 100 mg/kg and xylazine at 10 mg/kg were injected intraperitoneally. Preprocedural analgesia with buprenorphine at 1-2 mg/kg was also administered prior to incision. 50,000 GL261 glioma cells were intracranially under stereotactic guidance using the following coordinates: 2 mm anterior of bregma, 2 mm lateral to midline and 3 mm depth. After the surgery, the mice were treated with atipamezole at 1 mg/kg subcutaneously and placed on a low-temperature heating pad during recovery. Mice were monitored at least twice a week and additional doses of analgesics were administered depending on the health status of the mice.

### Statistical analysis

All statistical analyses were performed with GraphPad Prism V8 software. The data were described as the mean or mean ± standard deviation (SD). For two groups comparison, two-tailed unpaired student’s t test was conducted. For multi-groups comparison, multiple t tests or one-way ANOVA with Tukey’s/Dunnett’s multiple comparisons test were used accordingly. Flow cytometric data were analyzed by FlowJo V10 software. p < 0.05 was set as the significance threshold.

## Acknowledgments

This work was partly supported by a generous gift from Team Schaldt and the Lou and Jean Malnati Brain Tumor Institute (MBTI) of the Robert H. Lurie Comprehensive Cancer Center of Northwestern University to J. Zhang, by startup funds awarded by the Department of Neurological Surgery, Northwestern University, and by R01NS138769 to C. Dmello and R37AI094595 to T.J. Hope. This work was supported by the Northwestern University RHLCCC Flow Cytometry Facility and a Cancer Center Support Grant (NCI CA060553). We acknowledge BioRender for providing the platform and elements used for scientific illustration.

## Authors’ Contributions

J. Zhang: Conceptualization, data curation, software, formal analysis, investigation, visualization, methodology, writing-original draft, writing-review and editing. E.J. Allen: Data curation, methodology. V.A. Arrieta: Methodology, software, visualization, formal analysis. N. Zhou: Data curation. H. Ali: Data curation. V.R. Alluri: Data curation. M.D. McRaven: Investigation. S. Barajas: Methodology. A.M. Sonabend: Resources. A.B. Heimberger: Resources. Y. Liu: Methodology. A. Chande: Methodology. A.U. Ahmed: Resources. P. Jamshidi: Investigation-Neuropathological assessment. M.S. Lesniak: Resources. J.M. Miska: Validation, resources. C. Lee-Chang: Validation, resources. P. Zhang: Validation, supervision, resources. T. J. Hope: Resources, methodology. C. Dmello: Conceptualization, resources, supervision, funding acquisition, methodology, writing-review and editing.

