## Supplementary information for "Hematopoietic stem cell derived macrophage restricted delivery platform for gliomas"

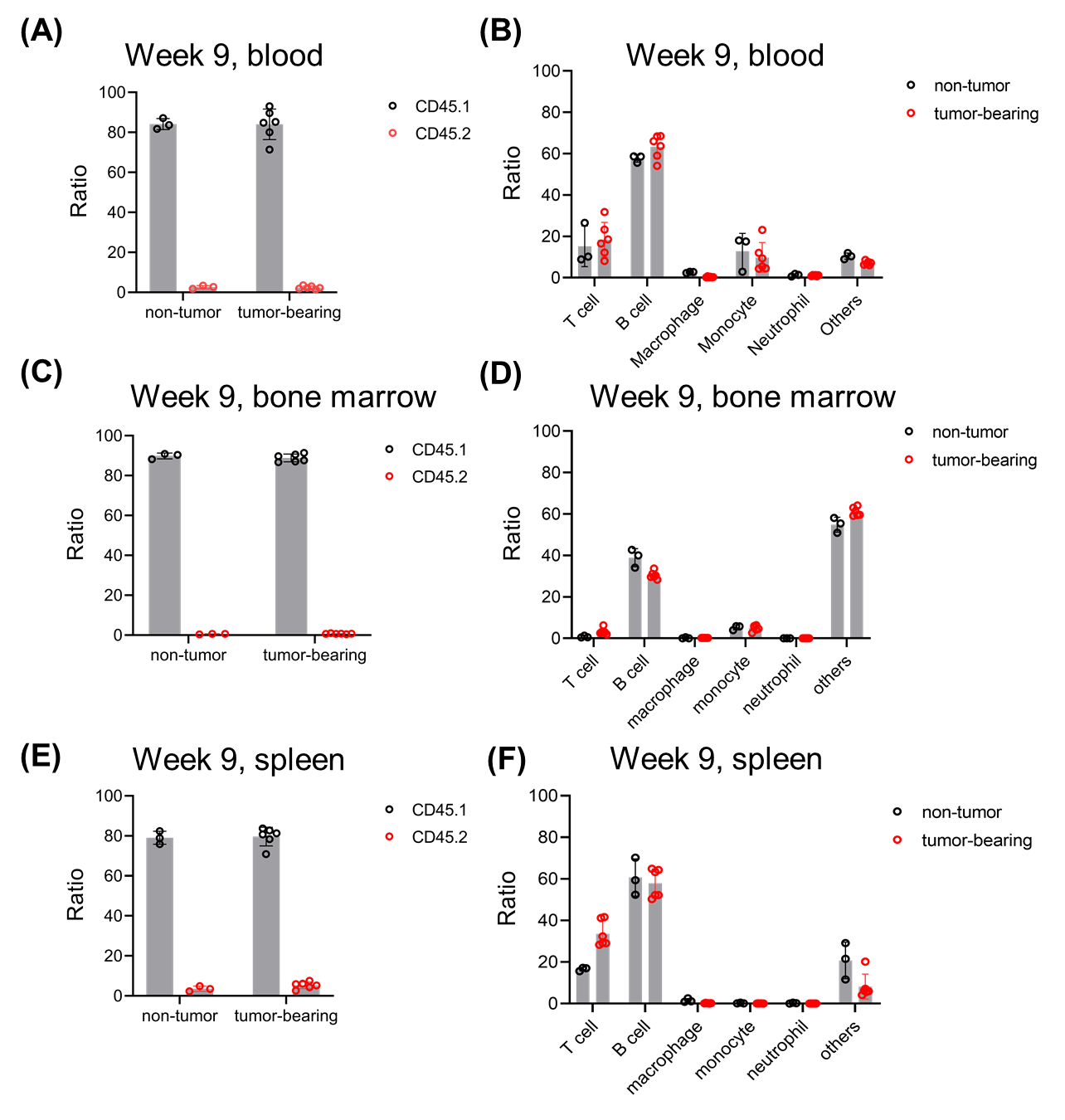

Figure S1. The ratio of donor-derived subpopulations in the blood, bone marrow, and spleen after HSC transplantation in non-tumor (n=3) and tumor-bearing mice (n=6). (A) The ratio of CD45.1^+^ cells in PBMC at week 9 post CD45.1 HSCs transplantation from non-tumor and tumor-bearing mice. (B) The distribution of subpopulations in PBMC at week 9 post CD45.1 HSCs transplantation from non-tumor and tumor-bearing mice. (C) The ratio of CD45.1^+^ cells in bone marrow at week 9 post CD45.1 HSCs transplantation in non-tumor and tumor-bearing mice. (D) The distribution of subpopulations in bone marrow at week 9 post CD45.1 HSCs transplantation from non-tumor and tumor-bearing mice. (E) The ratio of CD45.1^+^ cells in the spleen at week 9 post CD45.1 HSCs transplantation from non-tumor and tumor-bearing mice. (F) The distribution of subpopulations in the spleen at week 9 post CD45.1 HSCs transplantation from non-tumor and tumor-bearing mice.

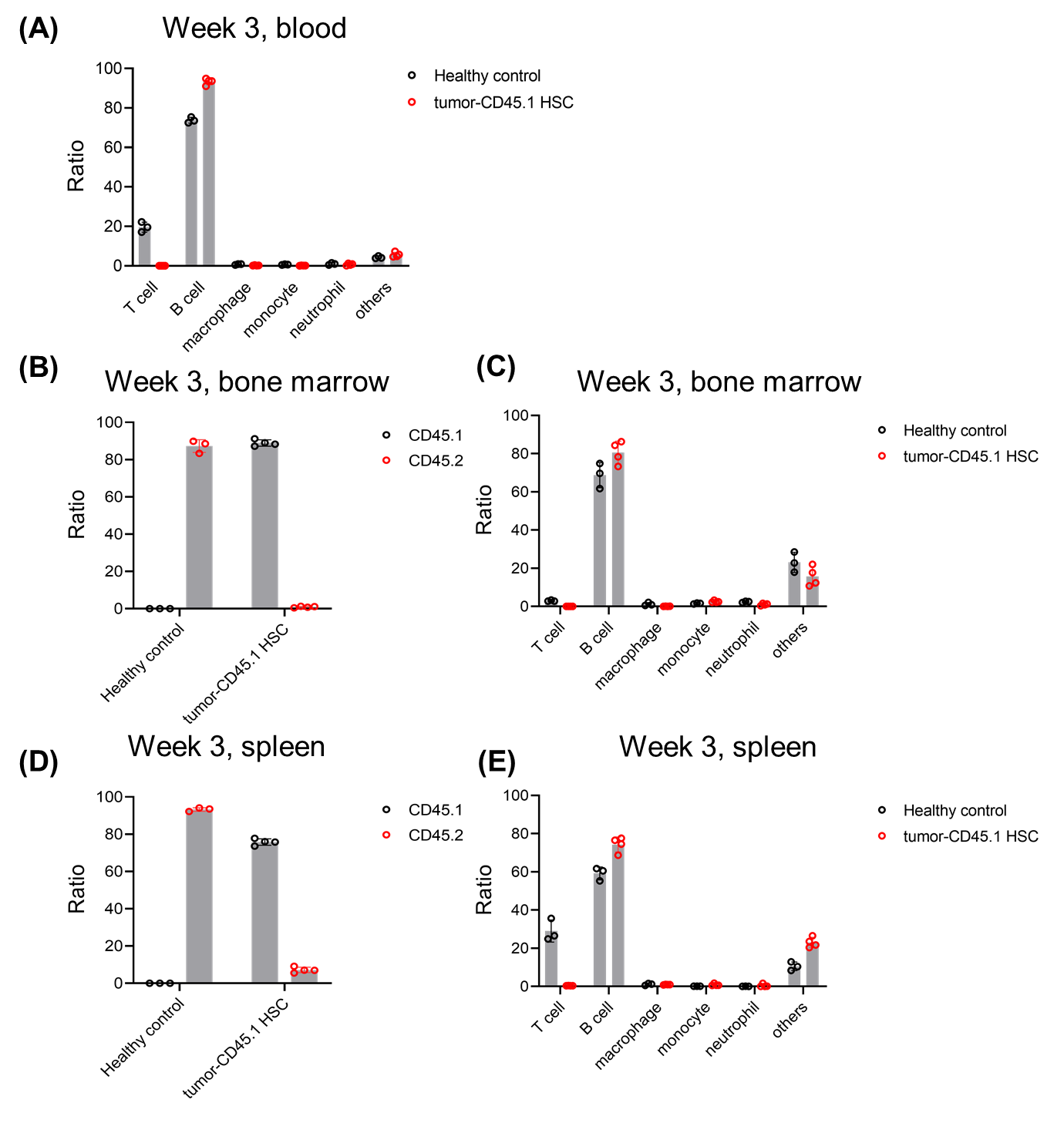
Figure S2. The ratio of donor-derived subpopulations in the blood, bone marrow, and spleen in healthy control (n=3) and CD45.1 HSCs transplanted tumor-bearing mice (n=4). (A) The distribution of subpopulations in blood PBMC from healthy control and CD45.1 HSCs transplanted tumor-bearing mice. (B) The ratio of CD45.1^+^ cells in bone marrow from healthy control and CD45.1 HSCs transplanted tumor-bearing mice. (C) The distribution of subpopulations in bone marrow from healthy control and CD45.1 HSCs transplanted tumor-bearing mice. (D) The ratio of CD45.1^+^ cells in the spleen from healthy control and CD45.1 HSCs transplanted tumor-bearing mice. (E) The distribution of subpopulations in the spleen from healthy control and CD45.1 HSCs transplanted tumor-bearing mice.

| **Name** | **Forward** | **Reverse** |
| --- | --- | --- |
| Mouse CD68 | GGGGCTCTTGGGAACTACAC | GTACCGTCACAACCTCCCTG |
| Mouse β-actin | GCTCCTAGCACCATGAAGAT | GTGTAAAACGCAGCTCAGTA |
| WPRE | TTGCCACGGCGGAACTCA | AAGGCGAAGACGCGGAAG |
| Mouse RPP30 | CTGCCCAGTGGTTTACGTCT | TTACACGGGCACCTCACTTC |

Table S1. List of primers used in this study.

Table S2. List of antibodies for flow cytometry analysis used in this study.

| **Antigen** | **Fluorochrome** | **Clone** | **Manufacturer** | **Cat #** |
| --- | --- | --- | --- | --- |
| CD206 | FITC | C068C2 | BioLegend | 141703 |
| F4/80 | APC | BM8 | BioLegend | 123115 |
| CD3 | FITC | 17A2 | BioLegend | 100203 |
| CD19 | Alexa Fluor® 700 | 6D5 | BioLegend | 115527 |
| CD45.1 | APC | A20 | BioLegend | 110713 |
| CD45.2 | Brilliant Violet 510 | 104 | BioLegend | 109837 |
| F4/80 | Pacific Blue | BM8 | BioLegend | 123123 |
| Ly-6C | Brilliant Violet 605 | HK1.4 | BioLegend | 128035 |
| Ly-6G | PerCP/Cyanine5.5 | 1A8 | BioLegend | 127615 |
| Viability Dye | eFluor™ 780 | / | eBioscience | 65-0865-14 |
| CD45 | Brilliant Violet 510 | 30-F11 | BioLegend | 103138 |
| CD11b | Brilliant Violet 711 | M1/70 | BioLegend | 101242 |
| CD117 | APC | 2B8 | BioLegend | 105812 |
| CD68 | PE/Cyanine7 | FA-11 | BioLegend | 137015 |
| Biotin | PE | 1D4-C5 | BioLegend | 409003 |
